# Enabling genotype-only local ancestry inference using statistically phased reference panels

**DOI:** 10.64898/2026.12.29.777350

**Authors:** Shanshan Xu, Xuejin Gu, Yongqing Zeng, George D. Song, Xiaojun Zhu, Qing Song, Li Ma

**Affiliations:** Institute for Artificial Intelligence in Regulatory Genomics, Guangdong Pharmaceutical University, Guangzhou, China; Department of Computer Science, Stanford University, Stanford, California, USA; 4DGENOME Inc, Palo Alto, California, USA

**Keywords:** local ancestry inference, genotype data, reference panels, statistical phasing, Beagle, Lumiria

## Abstract

Many population-genetic datasets are distributed as unphased diploid genotypes, which prevents their direct use as reference panels in haplotype-based local ancestry inference (LAI). Here we evaluated a genotype-input workflow that uses Beagle to phase reference population genotypes and Lumiria to infer local ancestry directly from unphased admixed target genomes. Across 796,678 chromosome 1 SNPs, we tested simulated CEU-YRI admixed individuals at generations 20, 40, 60, 80, and 100 (10 targets per generation) and compared the resulting ancestry profiles with those from a standard phased aMAP pipeline. Mean SNP-level accuracy for Lumiria was 99.39%, 99.39%, 99.41%, 99.17%, and 99.19% across the five generations, respectively. When artificial phase switches were introduced into the reference haplotypes, five-generation mean accuracy was 99.336% with no switches, 99.234% at 1,000 switches, and 97.630% at 10,000 switches. In four real ASW genomes, chromosome 1 ancestry calls matched the main tracts inferred by the phased workflow. These results show that statistically phased genotype collections can serve as reliable reference panels for LAI of unphased admixed genomes when phased references are unavailable.

## Introduction

Local ancestry inference (LAI) assigns ancestral population origins to chromosomal segments along admixed genomes, enabling studies of admixture history and ancestry-specific genetic variation (Ma et al., 2014; Maples et al., 2013). The utility of LAI depends heavily on the ancestral populations available in the reference panel, and underrepresentation of diverse human populations remains a practical bottleneck for genomic studies (S. R. Browning et al., 2026; Popejoy & Fullerton, 2016).

Most population genetic resources are available only as unphased diploid genotypes, whereas widely used LAI methods such as RFMix, aMAP, and FLARE rely on phased haplotype reference panels (S. R. Browning et al., 2023; Ma et al., 2014; Maples et al., 2013). Although some tools, such as ELAI, accept unphased genotypes (Guan, 2014), statistical phasing offers a straightforward way to convert diploid population datasets into haplotype references. Beagle is widely used for large-scale haplotype reconstruction from population genotypes (B. L. Browning et al., 2021), and statistically phased references have been adopted in prior LAI evaluations with aMAP and reference panel construction for FLARE (S. R. Browning et al., 2023; Ma et al., 2014).

In this study, we phased CEU and YRI reference genotypes with Beagle and inferred local ancestry directly from unphased admixed target genotypes using Lumiria. We evaluated this genotype-input pipeline against a conventional phased aMAP workflow using simulated admixed individuals with known ancestry truth, reference-phase perturbation tests, and four real ASW genomes. Because the two workflows differ in both input phasing and inference software, our comparison evaluates their end-to-end performance.

## Materials and methods

### Genotype data and reference panels

Genotype and phased haplotype data were obtained from the 1000 Genomes Project (KGP) (1000 Genomes Project Consortium, 2015; Byrska-Bishop et al., 2022), using CEU (Utah residents with Northern and Western European ancestry) and YRI (Yoruba in Ibadan, Nigeria) as the two reference populations. All analyses were performed on a shared panel of 796,678 chromosome 1 SNPs. The original KGP phased haplotypes served as the reference panel for the conventional aMAP workflow, while diploid genotypes from the same reference individuals were phased with Beagle to construct the reference panel for Lumiria. Founders and closely related individuals were excluded from the aMAP reference panel.

### Simulated admixed genomes

Admixed genomes were generated with a custom Python pedigree simulator initialized from three CEU and three YRI founders with known pedigree relationships. At each generation, parental haplotypes were transmitted with recombination while recording the ancestral origin of every SNP as ground truth. Starting from 20 individuals, the simulated population increased by 10 individuals per generation up to a maximum size of 99 and was propagated for 100 generations. Ten individuals were sampled at each of generations 20, 40, 60, 80, and 100, yielding 50 simulated target genomes in total.

### Reference phasing and LAI

CEU and YRI reference genotypes were phased with Beagle (B. L. Browning et al., 2021) using a genetic map, with no external phased reference panel and imputation disabled (impute=false). Using this Beagle-phased reference, Lumiria inferred local ancestry directly from unphased target genotypes with window parameters minWinSize=80, winStep=50, and maxWinSize=800. For comparison, aMAP was run on the same marker panel using the original KGP phased reference haplotypes and phased target genomes, with minWinSize=20, winStep=10, and maxWinSize=200 (Ma et al., 2014). Chromosome-level ancestry tracts were visualized using AncestryView across four categories: CEU, YRI, other, and common.

### Reference-phase perturbations and accuracy assessment

To assess sensitivity to phasing errors in the reference panel, we introduced artificial phase switches into the original KGP reference haplotypes while keeping each individual’s diploid genotypes unchanged. We tested an unperturbed control (0 switches) alongside six perturbation levels (10, 50, 200, 1,000, 5,000, and 10,000 switch events), holding the admixed target genotypes and Lumiria parameters constant across all runs. SNP-level accuracy was calculated by comparing inferred ancestry calls against the simulated ground truth. Generation-specific mean accuracies across the 10 targets per generation are reported in Table 1 and across perturbation conditions in Table 2; the arithmetic mean across the five generations is plotted in Fig. 3.

**Table 1.** Mean Lumiria local ancestry accuracy using Beagle-phased CEU/YRI references for simulated admixed targets.

| **Generation** | **Targets** | **Mean accuracy (%)** |
|---|---|---|
| 20 | 10 | 99.39 |
| 40 | 10 | 99.39 |
| 60 | 10 | 99.41 |
| 80 | 10 | 99.17 |
| 100 | 10 | 99.19 |

**Table 2.**
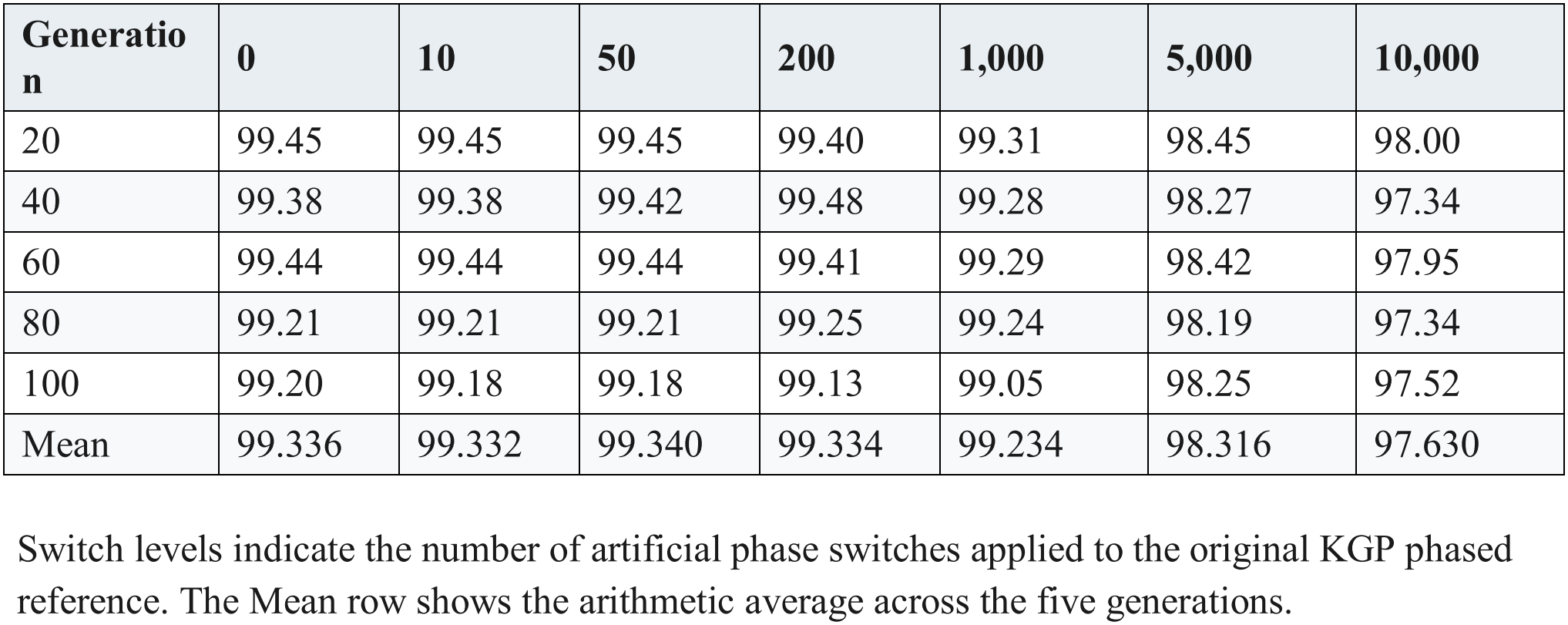
Mean Lumiria local ancestry accuracy (%) by generation across imposed reference-phase perturbation conditions.

| **Generation** | **0** | **10** | **50** | **200** | **1,000** | **5,000** | **10,000** |
|---|---|---|---|---|---|---|---|
| 20 | 99.45 | 99.45 | 99.45 | 99.40 | 99.31 | 98.45 | 98.00 |
| 40 | 99.38 | 99.38 | 99.42 | 99.48 | 99.28 | 98.27 | 97.34 |
| 60 | 99.44 | 99.44 | 99.44 | 99.41 | 99.29 | 98.42 | 97.95 |
| 80 | 99.21 | 99.21 | 99.21 | 99.25 | 99.24 | 98.19 | 97.34 |
| 100 | 99.20 | 99.18 | 99.18 | 99.13 | 99.05 | 98.25 | 97.52 |
| Mean | 99.336 | 99.332 | 99.340 | 99.334 | 99.234 | 98.316 | 97.630 |

Switch levels indicate the number of artificial phase switches applied to the original KGP phased reference. The Mean row shows the arithmetic average across the five generations.

### Real admixed genomes

We also analyzed chromosome 1 ancestry profiles in four ASW (African ancestry in Southwest USA) individuals (NA19836, NA19918, NA20129, and NA20358), comparing the phased aMAP and genotype-input Beagle-Lumiria workflows under the same CEU and YRI reference definitions. Each ASW genome was additionally evaluated across the six reference-phase perturbation levels.

## Results

### High LAI accuracy using genotype-derived reference panels

Using Beagle-phased CEU and YRI reference genotypes, Lumiria accurately inferred local ancestry directly from unphased admixed targets (Fig. 1). Mean SNP-level accuracy remained above 99% across all five sampled generations, ranging from 99.17% at generation 80 to 99.41% at generation 60 (Table 1; Fig. 2A). At generation 100, the inferred chromosome 1 ancestry tracts were highly concordant with those produced by the phased aMAP workflow (Fig. 2B), with consistent paired profiles also observed across generations 20-80 (Supplementary Figs. S1, S2, and S5).

**Figure 1.**
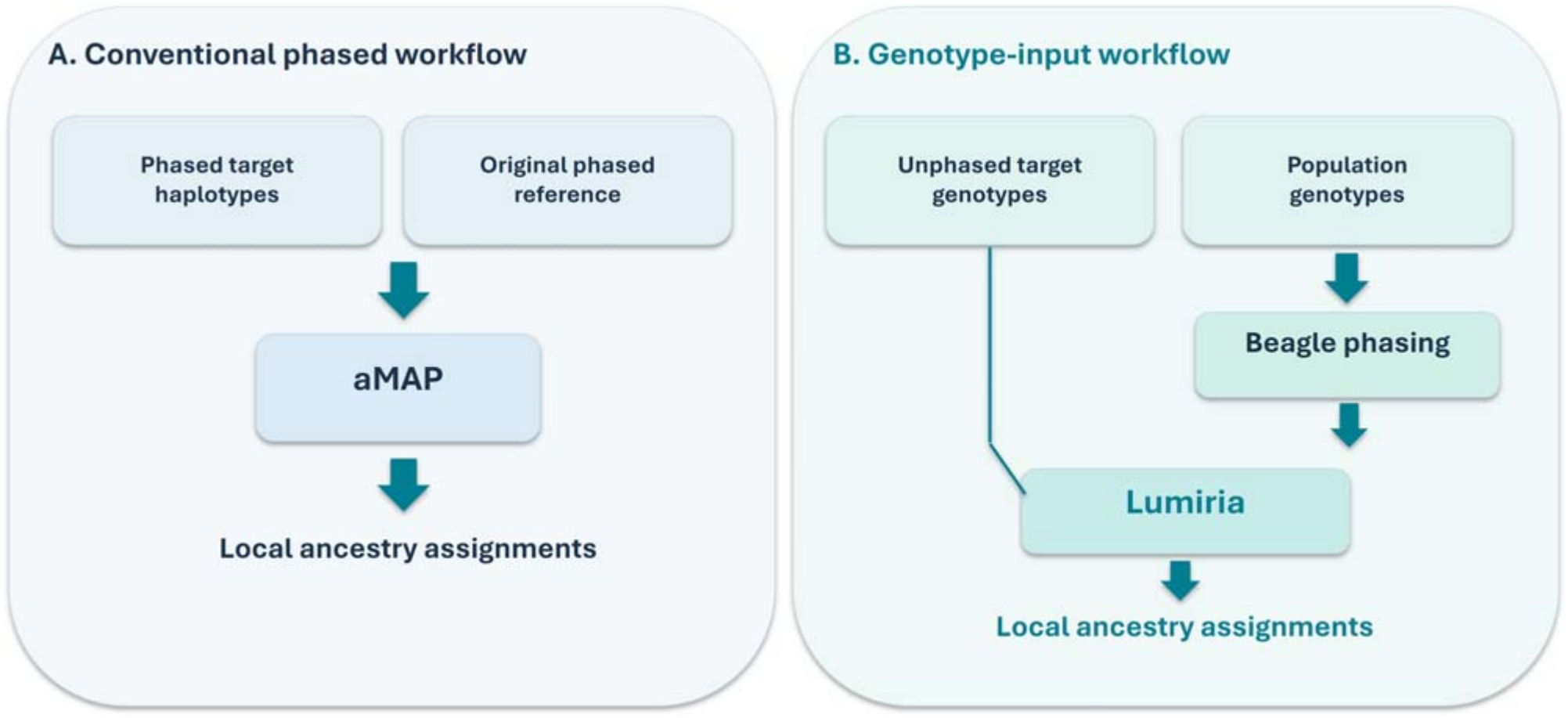
Genotype-input local ancestry inference using Beagle and Lumiria. (A) Conventional workflow using phased admixed targets and original phased KGP reference haplotypes with aMAP. (B) Genotype-input workflow in which population reference genotypes are phased with Beagle and unphased admixed target genotypes are analyzed directly with Lumiria.

**Figure 2.**
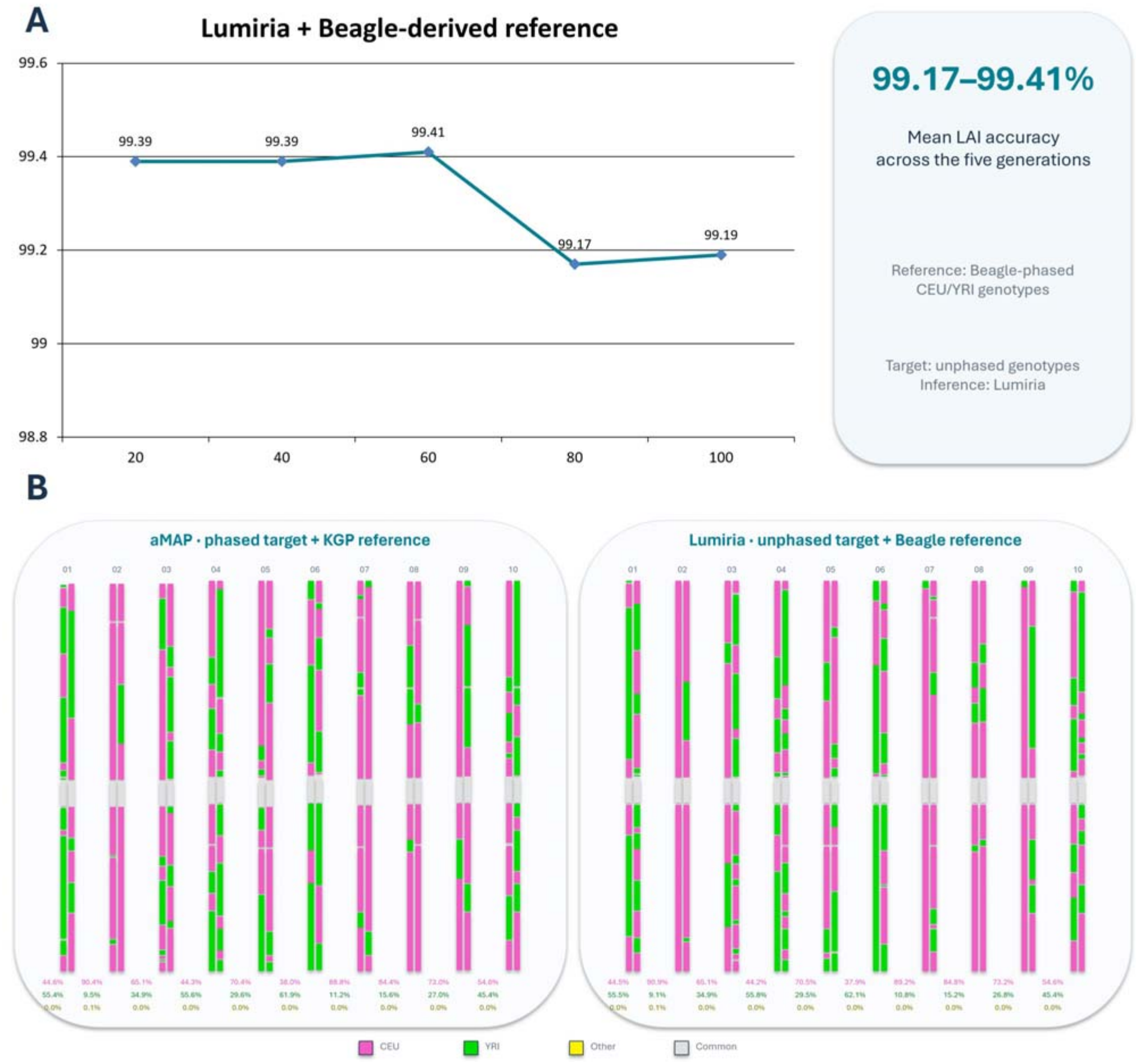
Accuracy and chromosome-level ancestry profiles for the genotype-input workflow. (A) Mean Lumiria accuracy across generations 20, 40, 60, 80, and 100 (10 simulated targets per generation). (B) Representative generation-100 ancestry profiles from phased aMAP and genotype-input Beagle-Lumiria. Pink, CEU; green, YRI; yellow, other; gray, common.

### Robustness to reference-phase perturbation

Introducing low-to-moderate numbers of reference-phase switches had minimal impact on LAI accuracy (Table 2; Fig. 3). Across the five generations, mean accuracy was 99.336% without switches, 99.334% at 200 switches, and 99.234% at 1,000 switches, before decreasing to 98.316% at 5,000 switches and 97.630% at 10,000 switches (a 1.706-percentage-point drop from the unperturbed baseline). Consistent with these aggregate results, the estimated CEU ancestry proportion of a representative generation-100 target (78-8638-1117) stayed within 70.2-70.8% across the phased aMAP comparator, the Beagle-phased reference, and all six perturbation levels (Supplementary Fig. S6; Supplementary Table S2).

**Figure 3.**
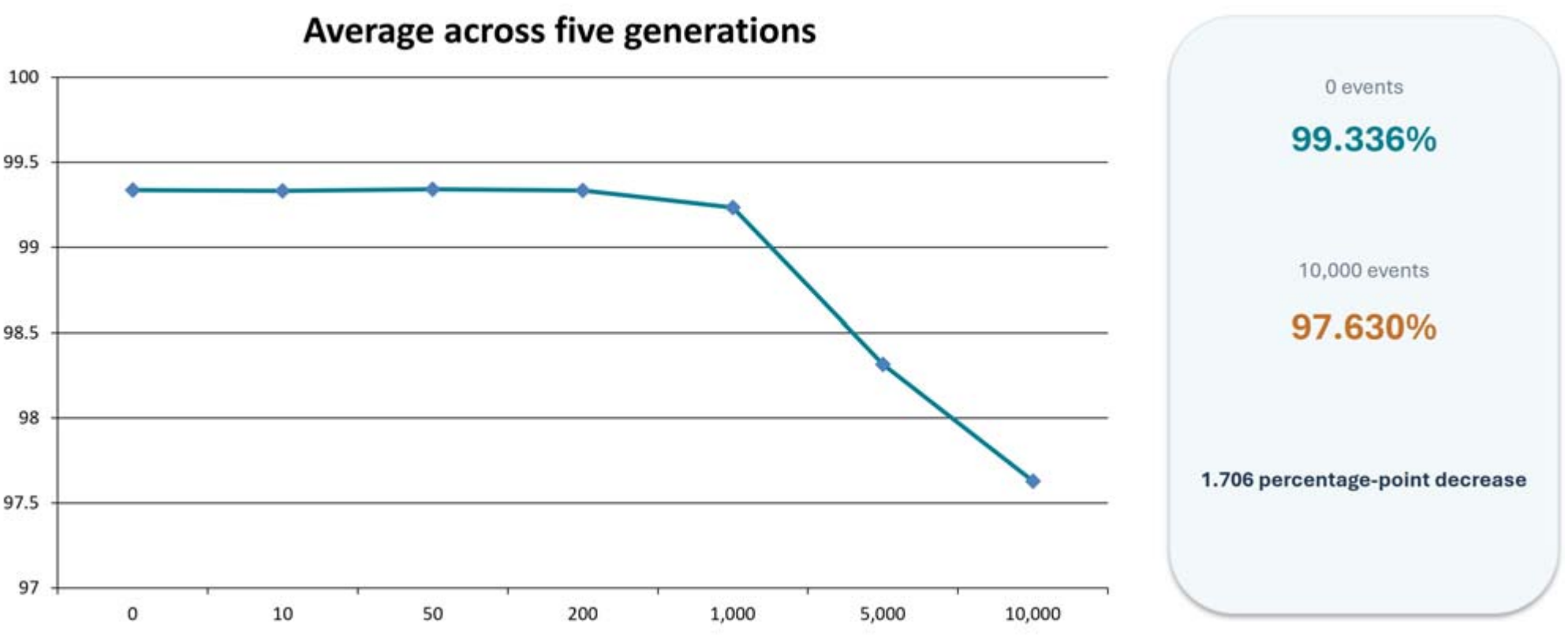
Effect of induced reference-phase switches on LAI accuracy. Points show the arithmetic mean across the five sampled generations at 0, 10, 50, 200, 1,000, 5,000, and 10,000 imposed switch events in the original phased reference.

### Ancestry profiles in real ASW genomes

In the four real ASW individuals, chromosome 1 ancestry profiles showed close agreement between the two workflows (Fig. 4). Phased aMAP estimated CEU fractions of 16.0%, 18.9%, 25.3%, and 17.6% for NA19836, NA19918, NA20129, and NA20358, respectively, compared with 14.8%, 18.0%, 24.5%, and 16.6% from Beagle-Lumiria. Both methods recovered the same major CEU and YRI chromosomal segments, and these profiles remained stable across the reference-phase perturbation conditions (Supplementary Figs. S3 and S4).

**Figure 4.**
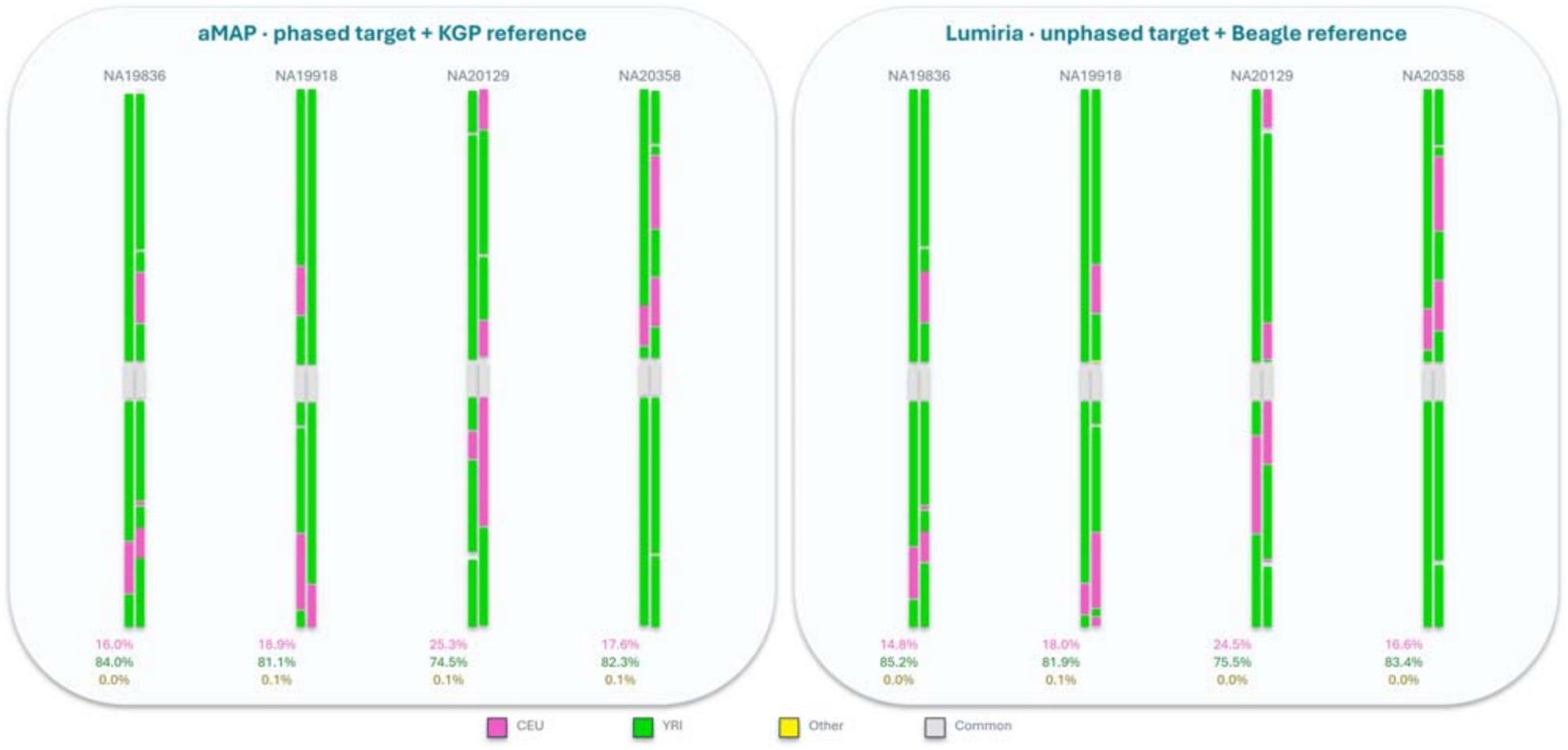
Chromosome 1 local ancestry profiles in four ASW individuals. Paired ancestry profiles from phased aMAP and genotype-input Beagle-Lumiria are shown for NA19836, NA19918, NA20129, and NA20358. Colors are as in Fig. 2.

## Discussion

Our results indicate that statistically phased reference haplotypes support accurate local ancestry inference directly from unphased target genotypes. In the CEU-YRI pedigree simulations, Beagle-Lumiria maintained >99% mean SNP-level accuracy through 100 generations of admixture, and in four real ASW individuals it reproduced the major chromosome 1 ancestry tracts identified by the conventional phased aMAP workflow.

Converting population genotype collections into haplotype reference panels via statistical phasing avoids the need for experimentally phased references, an approach already used in prior LAI studies (S. R. Browning et al., 2023; Ma et al., 2014). Pairing Beagle-phased references with Lumiria further removes the target-phasing step, allowing unphased admixed genomes to be analyzed directly whenever only diploid reference genotypes are available.

In the perturbation experiments, mean accuracy was virtually unchanged up to 200 imposed switches (99.336% vs. 99.334%), remained above 99.2% at 1,000 switches, and stayed at 97.630% even after 10,000 switches. Thus, local ancestry signals in this CEU-YRI setting remained largely intact despite extensive disruption of reference haplotype phase, consistent with previous observations that phasing errors in references and targets can influence LAI performance differently (Avadhanam & Williams, 2025).

Several limitations should be noted. Our benchmark focused on two genetically diverged source populations (CEU and YRI) on chromosome 1 with 10 targets per generation, and did not test closely related ancestral populations, sparser marker densities, or smaller reference cohorts. In addition, the four ASW individuals allow a workflow comparison on empirical data but do not provide ground-truth accuracy. Finally, statistical phasing cannot address missing ancestral populations, and reference-panel mismatch remains an independent challenge for LAI (S. R. Browning et al., 2026; Popejoy & Fullerton, 2016).

### Ethics approval and consent to participate

This study involved secondary analysis of publicly available, de-identified genomic data from the 1000 Genomes Project. No new participants were recruited, no new biological specimens were collected, and no identifiable private information was accessed. Ethics approval and informed consent for the original data collection were obtained by the 1000 Genomes Project under its original study protocols. No additional participant consent was sought for the present secondary analysis.

### Consent for publication

Not applicable. This manuscript contains no identifiable personal information. Individual-level genomic data were obtained from the publicly released 1000 Genomes Project and are presented only under project sample identifiers.

## Availability of data and materials

The genotype data analyzed in this study were obtained from the 1000 Genomes Project and are publicly available through the International Genome Sample Resource (IGSR). All simulation scripts, benchmarking pipelines, software parameters, processed inputs, evaluation outputs, and plotting code are permanently archived in 10.5281/zenodo.25762398.

## Authors’ contributions

Q.S. and L.M. conceived and designed the study, coordinated the research, and supervised the project. S.X., X.G., Y.Z., and G.D.S. developed and implemented the analytical workflow. S.X. performed the main computational analyses, simulations, and benchmarking experiments, while Y.Z., X.G., and G.D.S. contributed to method implementation, data processing, and result validation. S.X., Q.S., and L.M. drafted and revised the manuscript with input from all authors. All authors read and approved the final manuscript.

## Acknowledgements

We thank the 1000 Genomes Project and its participants for making the genomic data used in this study publicly available. Computational analyses were supported by the computing resources of the Institute for Artificial Intelligence in Regulatory Genomics, Guangdong Pharmaceutical University.

