## Supplemental Methods and Table S1, S2, Figure S1-S6 for "Enabling genotype-only local ancestry inference using statistically phased reference panels"

### Supplementary methods

#### S1. Data and reference preparation

CEU and YRI reference genotypes and originally phased haplotypes were obtained from the 1000 Genomes Project (KGP), using a shared set of 796,678 SNPs on chromosome 1. Reference genotypes were statistically phased with Beagle using a genetic map, with impute=false and no external phased reference panel. The original phased haplotypes were used for aMAP, whereas the Beagle-phased haplotypes were used for Lumiria.

#### S2. Simulated admixture

The pedigree-based simulator was initialized with three CEU and three YRI founders, transmitting parental haplotypes with recombination while tracking SNP-level ancestry labels as ground truth. Starting from 20 individuals, the population expanded to a maximum of 99 individuals and was simulated for 100 generations. Ten admixed targets were sampled from each of generations 20, 40, 60, 80, and 100.

#### S3. Reference-phase perturbation

Artificial phase switches (10, 50, 200, 1,000, 5,000, or 10,000 events) were introduced into the original KGP phased reference haplotypes, with an unperturbed reference serving as the control. Each switch altered reference phase assignments while preserving diploid genotypes. Target genotypes and Lumiria parameters were held constant across all conditions. Aggregate accuracies are summarized in main Table 2 and Fig. 3.

#### S4. ASW targets

Chromosome 1 ancestry profiles were evaluated in four ASW individuals (NA19836, NA19918, NA20129, and NA20358), comparing the phased aMAP and genotype-input Beagle-Lumiria workflows as well as the six reference-phase perturbation conditions.

### Supplementary tables

**Supplementary Table S1.** Analysis settings.

| **Setting** | **Value** |
| --- | --- |
| Source populations | CEU; YRI |
| SNP panel | 796,678 chromosome 1 SNPs |
| Simulated target generations | 20, 40, 60, 80, 100; n=10 per generation |
| Beagle phasing | Genotype reference input; impute=false; genetic map; no external phased reference |
| Lumiria windows | minWinSize=80; winStep=50; maxWinSize=800 |
| aMAP windows | minWinSize=20; winStep=10; maxWinSize=200 |
| Imposed phase switches | 0, 10, 50, 200, 1,000, 5,000, 10,000 |
| ASW samples | NA19836, NA19918, NA20129, NA20358 |

**Supplementary Table S2.** Inferred ancestry fractions (%) for generation-100 target 78-8638-1117 across eight reference conditions.

| **Condition** | **CEU** | **YRI** | **Other** |
| --- | --- | --- | --- |
| aMAP phased comparator | 70.4 | 29.6 | 0.0 |
| Beagle-Lumiria | 70.5 | 29.5 | 0.0 |
| 10 switches | 70.6 | 29.4 | 0.0 |
| 50 switches | 70.8 | 29.2 | 0.0 |
| 200 switches | 70.7 | 29.3 | 0.0 |
| 1,000 switches | 70.6 | 29.4 | 0.0 |
| 5,000 switches | 70.2 | 29.8 | 0.0 |
| 10,000 switches | 70.3 | 29.7 | 0.0 |

### Supplementary figure legends

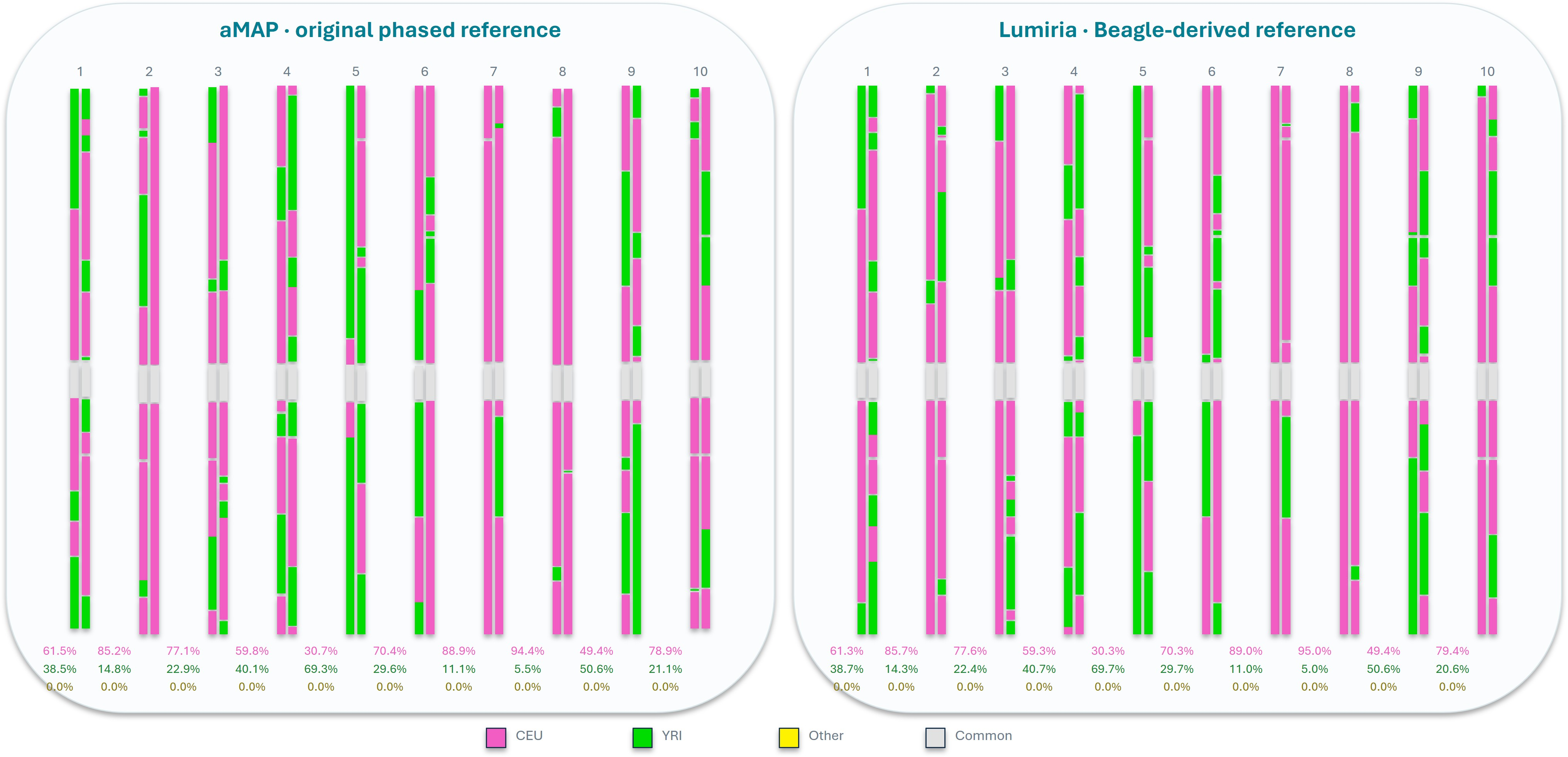

**Supplementary Figure S1.** Generation-20 chromosome-level ancestry profiles in simulated admixed targets. Phased aMAP (left) and genotype-input Beagle-Lumiria (right).

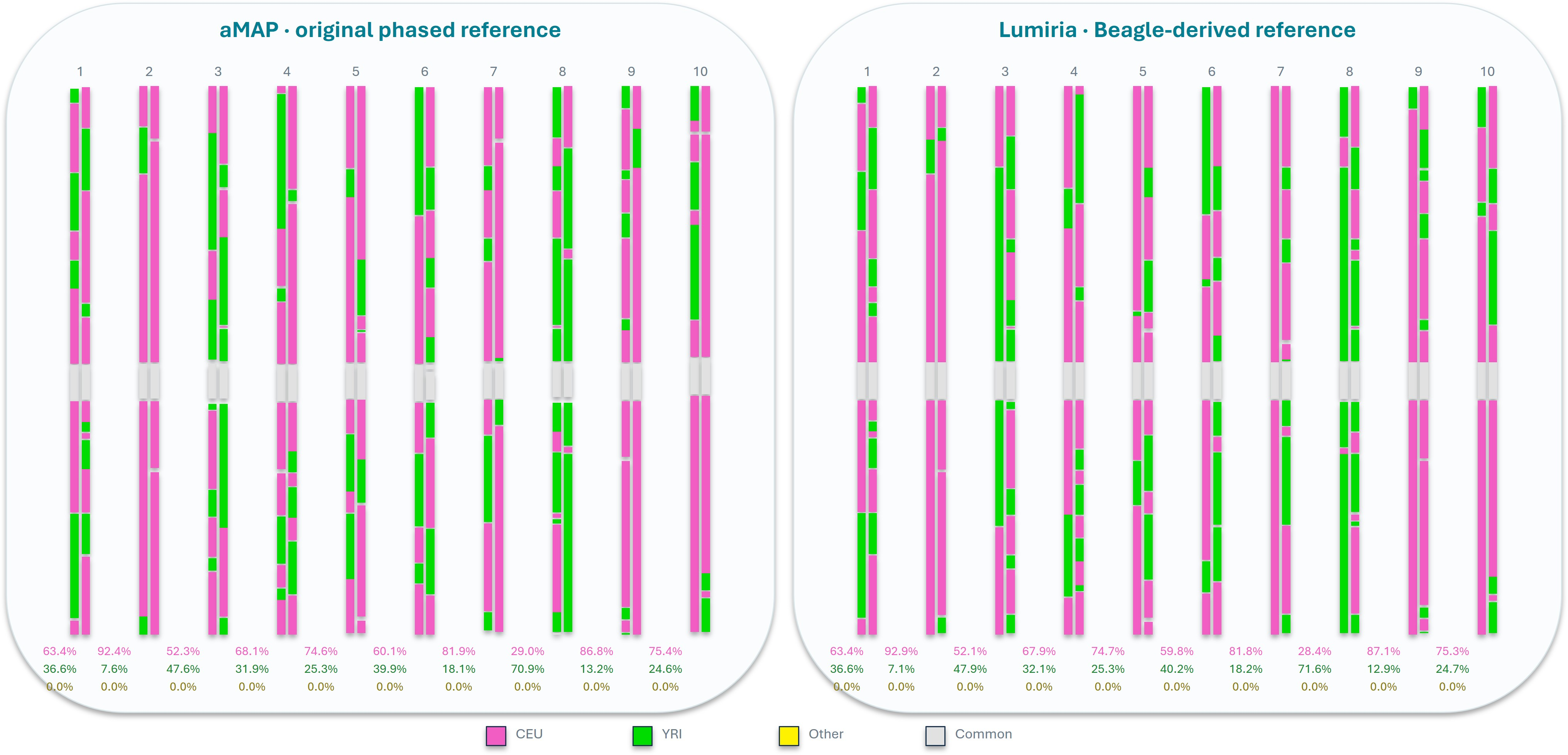

**Supplementary Figure S2.** Generation-40 chromosome-level ancestry profiles in simulated admixed targets from the phased aMAP and genotype-input Beagle-Lumiria workflows.

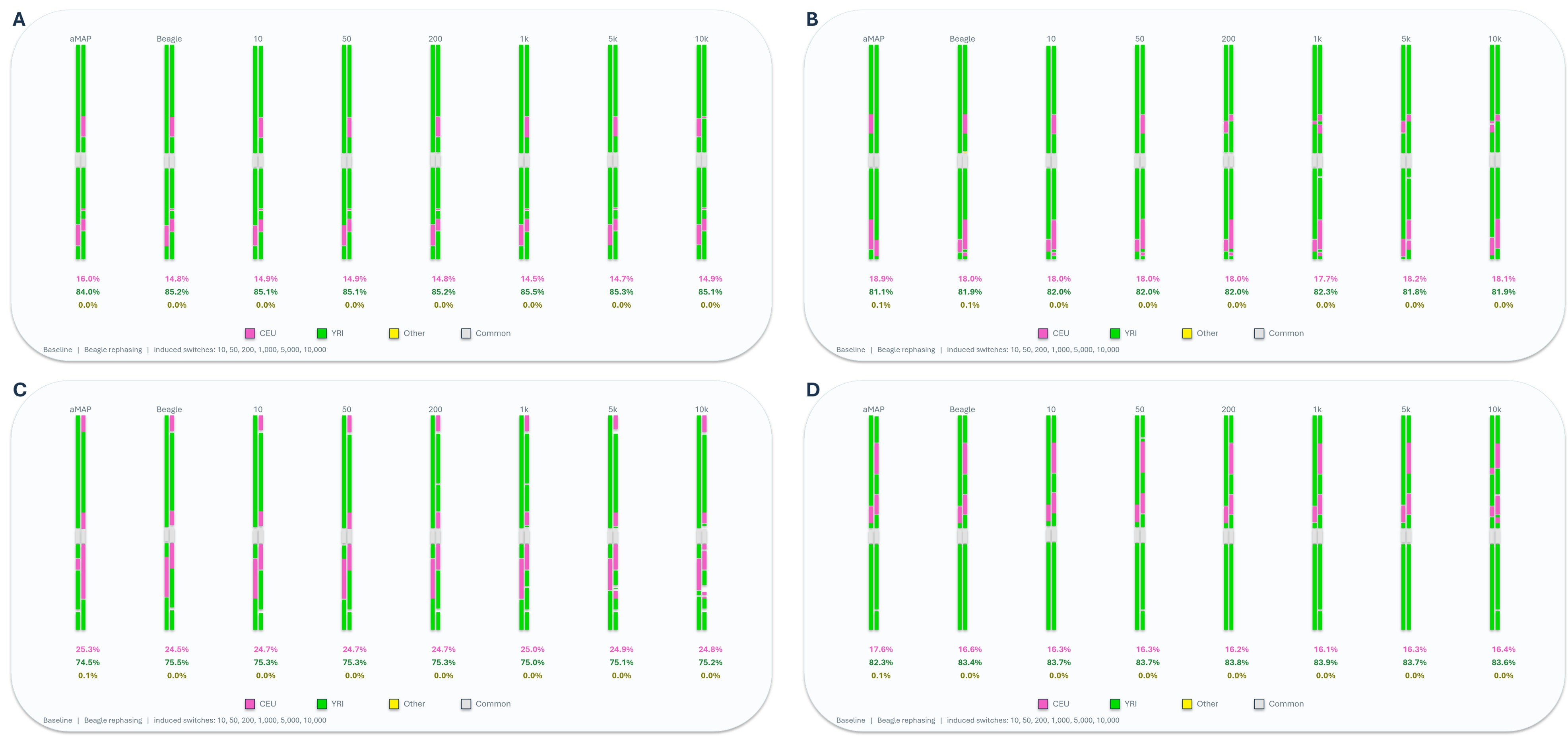

**Supplementary Figure S3.** Chromosome 1 ancestry profiles for ASW individuals (A) NA19836, (B) NA19918, (C) NA20129, and (D) NA20358. Columns compare phased aMAP, genotype-input Beagle-Lumiria, and Lumiria after 10, 50, 200, 1,000, 5,000, or 10,000 imposed reference switches.

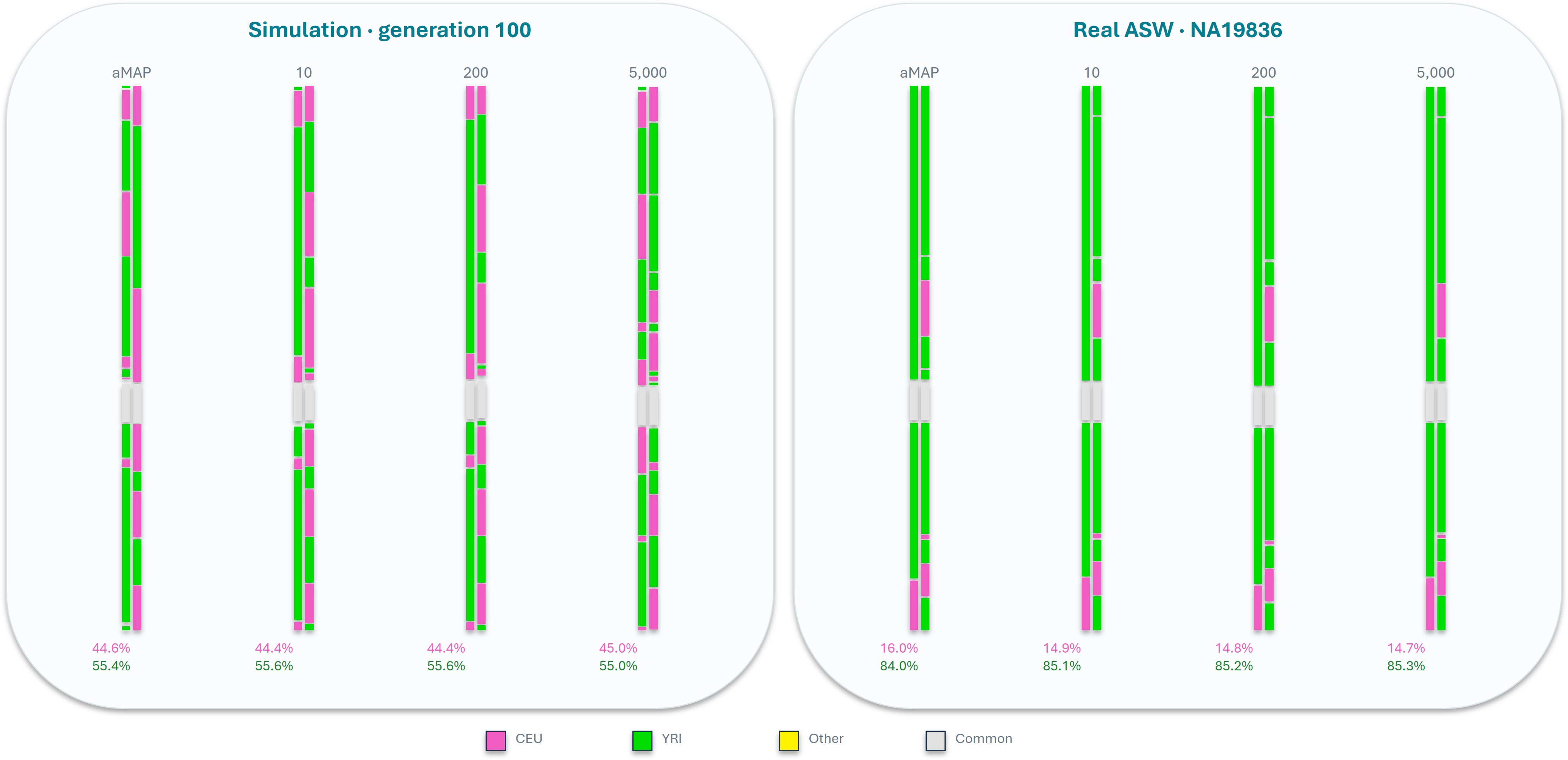

**Supplementary Figure S4.** Chromosome 1 ancestry profiles for a generation-100 simulated target and ASW individual NA19836, comparing phased aMAP with Lumiria after 10, 200, and 5,000 imposed reference switches.

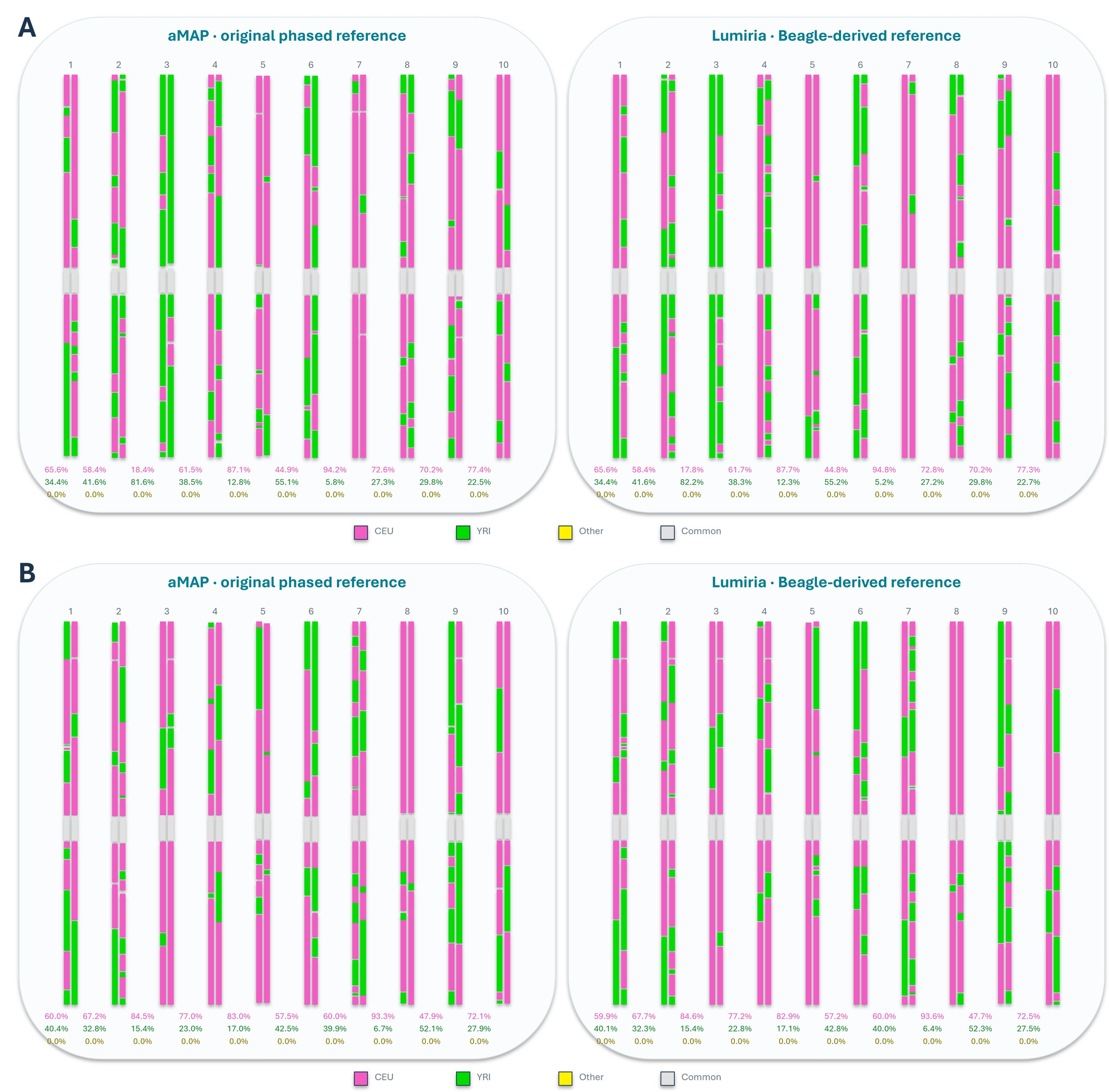

**Supplementary Figure S5.** Additional simulated ancestry profiles for (A) generation 60 and (B) generation 80, comparing phased aMAP and genotype-input Beagle-Lumiria.

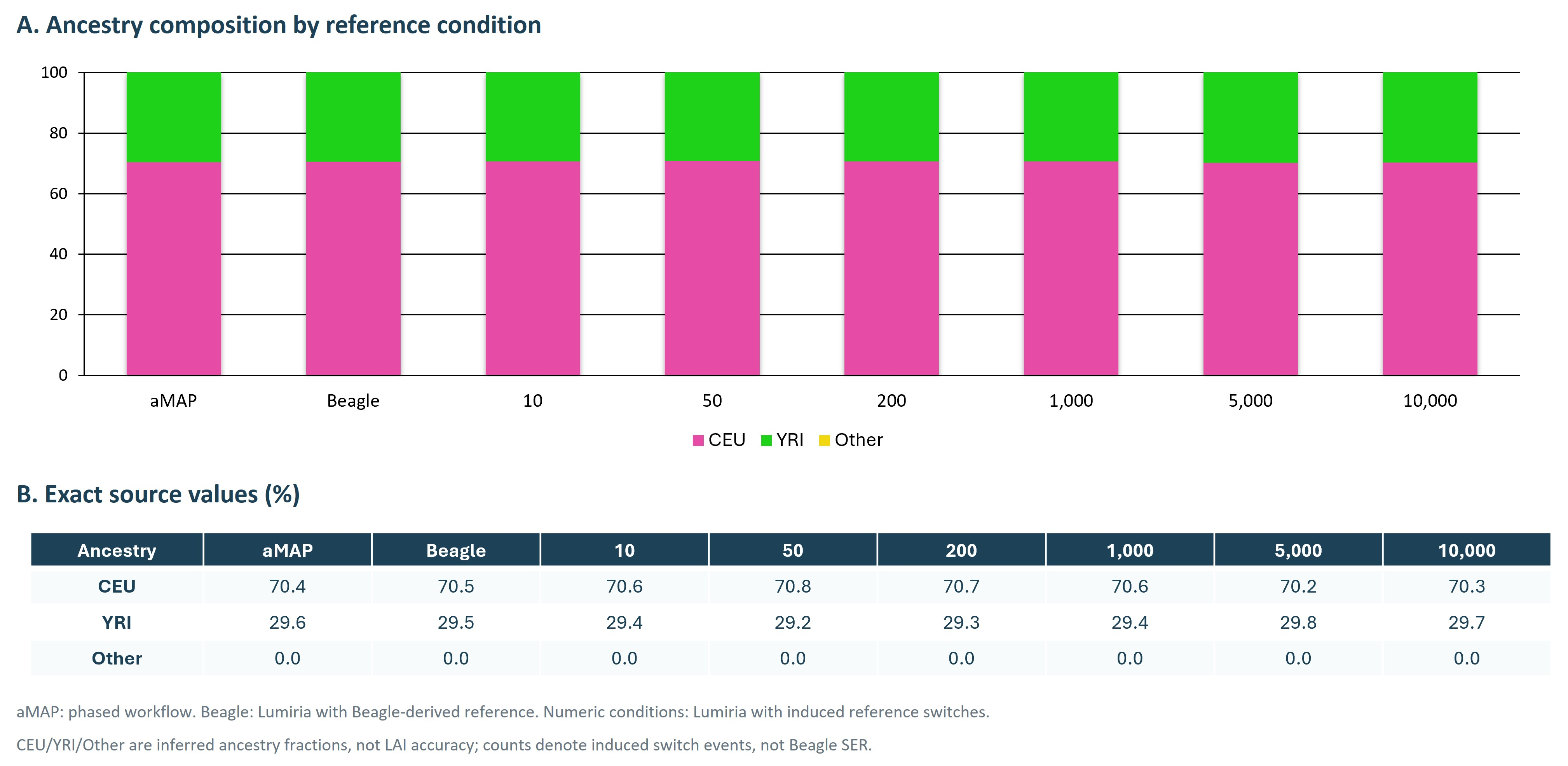

**Supplementary Figure S6.** Inferred ancestry proportions for generation-100 simulated target 78-8638-1117 across eight reference conditions. (A) CEU, YRI, and other ancestry fractions across conditions. (B) Corresponding percentages (also listed in Supplementary Table S2).
